# Strong Optogenetic Activation of Macaque V1 is Inefficiently Converted into Perceptual Detection

**DOI:** 10.64898/2026.12.15.774211

**Authors:** Marta Falkowska-Kisiel, Kumari Liza, Jaime Cadena-Valencia, Marcus Haag, Florian Lanz, Diego Ghezzi, Michael C. Schmid

## Abstract

Optogenetic stimulation of primary visual cortex (V1) could restore vision, yet how optogenetically evoked activity becomes perception is unknown. We trained two macaques to report visual, electrical or optogenetic V1 stimulation in a yes/no detection task, recording laminar activity during visual and optogenetic trials. Visual and electrical stimulation were reliably detected and scaled with contrast and current, whereas optogenetic sensitivity stayed near chance despite short-latency multi-unit responses that matched or exceeded visual responses in all layers of V1. Whereas visually evoked neural activity differed between detected and missed trials carrying choice-related signals, this was not the case for optogenetically evoked V1 activity. Optogenetic responses lacked the visual laminar onset sequence and followed a different population trajectory, and detection improved as that trajectory approached the visual one. Strong V1 activation can therefore be read out inefficiently, suggesting that reproducing visual population dynamics may matter more for prosthetic stimulation than activation strength.

**Highlights:**

- Visual and electrical stimuli were reliably detected by both macaques.
- Mean optogenetic sensitivity was near chance (d′ = 0.094 and −0.069).
- Optogenetic stimulation evoked strong, short-latency V1 activity.
- Optogenetic activity lacked the visual laminar sequence and population trajectory.
- Full-trial choice probability was near chance during optogenetic stimulation.
- Detection improved when optogenetic activity resembled the visual trajectory.

## Introduction

Stimulating primary visual cortex (V1) bypasses the eye and optic nerve and so remains available after disease or injury damages them. This principle of cortical visual prosthetics in humans is over half a century old: surface and intracortical stimulation V1 evokes punctate phosphenes at retinotopically predictable positions, and stimulating several electrodes together produces simple patterns^1,2^. Chronic intracortical arrays have since supported discrimination of letters and simple shapes^3^, and the recognizable forms benefited from stimulation in structured spatiotemporal sequences^4,5^.

In parallel to the work in humans, the macaque monkey has been established as an important model due to its similar visual system organisation and the monkeys’ capacity to execute perceptual reports via lever pressing or saccadic eye movements in response to electrical stimulation ^6–9^. Neuroimaging in rodents has revealed however also some limits of electrical microstimulation: it recruits neurons sparsely and at distances of up to millimeters by driving axons rather than the compact volume around the electrode tip^10^, so the activated population is neither local nor selected by cell class or layer. Optogenetic stimulation promises that selectivity, since light acts only on neurons that carry the opsin and are targeted using specific viral vectors. Research in mice demonstrated the full potential of reading and writing neural activity to support artificial vision^11^. Yet translating optogenetics from rodents to primates generally has proven to be challenging^12–14^. At the level of macaque V1, optogenetic activation is well established at the level of evoking neural responses^15–19^. Furthermore, activation of excitatory neurons can evoke saccades to the receptive field of the stimulated site and hence its presumed phosphene location^20–22^. Yet the majority of studies focused on optogenetic stimulation together with a visual target to modulate perception of a visual stimulus^15,17,23–25^.

Considering the mixed outcomes from optogenetic studies in macaques, we reasoned that a comparison of optogenetics to well-established visual and electrical stimulation in the same subjects and task would be desirable. We chose a yes/no detection task that allows the systematic manipulation of stimulus strength while dissociating also the locations of percept and motor response^18^. We also recorded the V1 electrophysiological activity using laminar arrays to either visual or optogenetic stimulation while the monkeys performed the yes/no detection task. The laminar organization between the rodent and the primate brain are fundamentally different^26–29^. As laminar coverage of optogenetic responses is largely undetermined thus far, we reasoned that it would be useful to compare laminar response profiles of visual and optogenetically evoked activity in relation to perceptual reports during the yes/no detection target.

## Results

### *Optogenetic V1 stimulation is detected near chance, unlike visual and* electrical stimulation

Two macaque monkeys performed a yes/no detection task^18^. A typical session assessed detection of a visual stimulus during 50% of trials, whereas the other 50% of trials interleaved contained no stimulus (catch trials). In addition to a block of visual stimulation, each session also contained also a block of either electrical or optogenetic stimulation with catch condition. The results were very clear: While the two monkeys correctly detected the presence of visual or electrical stimulation by executing a saccade to the left response target, and reliably reported the absence of stimulation during catch trials by saccading to the right, optogenetic stimulation did not drive reports reliably.

We quantified the detection performance across 67 visual, 81 optogenetic and 34 electrical recordings in Monkey G, and 34 visual, 88 optogenetic and 40 electrical recordings in Monkey C (Fig. 1C & D). Mean visual sensitivity d′ was calculated from the cumulative distributions of hits during stimulation trials and false alarms during catch trials. The d′ was 0.59 in Monkey G (95% CI [0.45, 0.73]) and 1.34 in Monkey C ([1.13, 1.56]). Electrical stimulation produced mean sensitivities of d′ = 1.40 ([1.19, 1.61]) and 1.27 ([0.93, 1.61]), respectively. Visual and electrical sensitivity distributions were shifted above zero in both animals (both p < 0.001).

**Figure 1.**
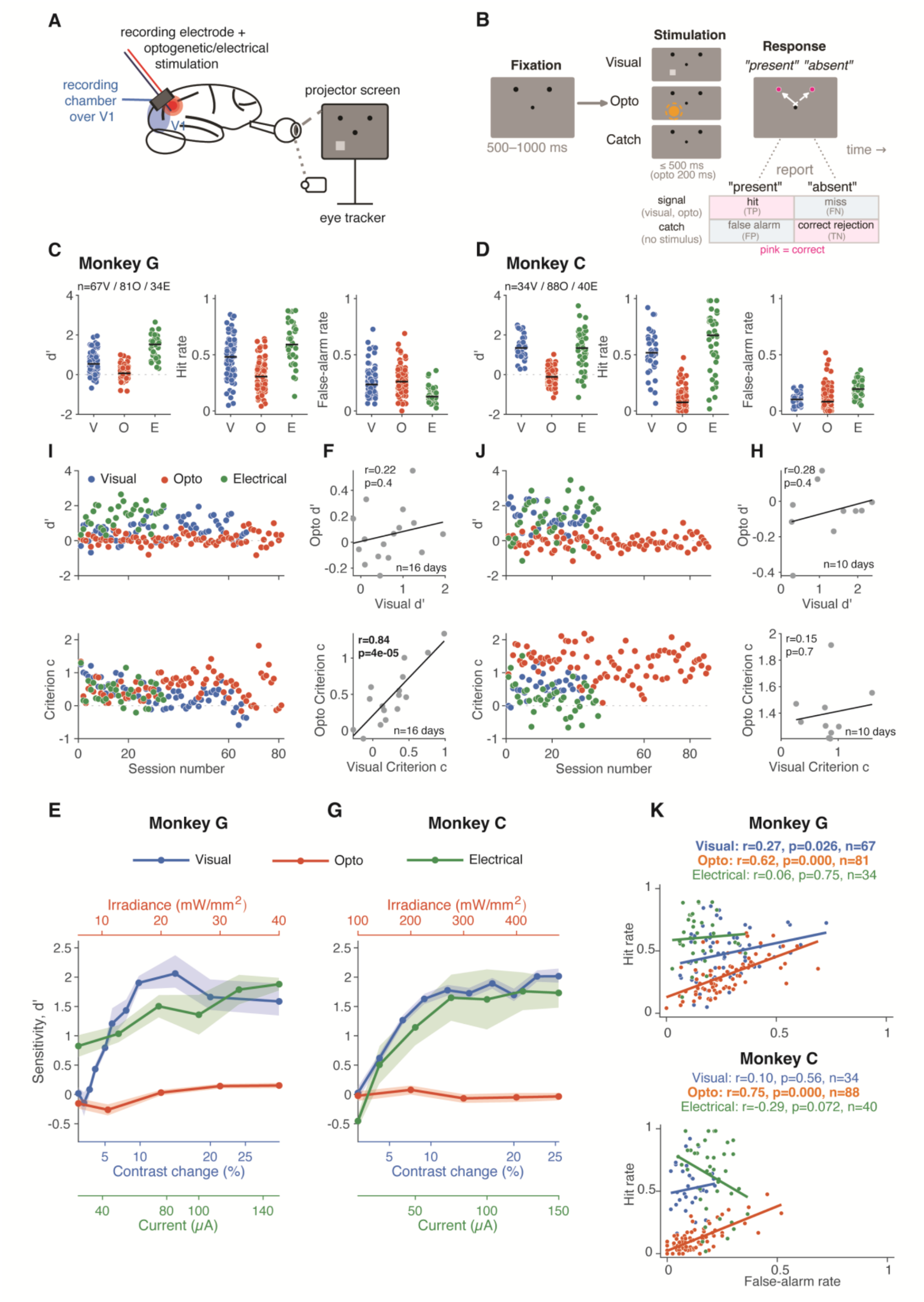
Detection of visual, optogenetic and electrical stimulation of V1. **(A)** Recording setup. Lateral view of the macaque brain showing the recording chamber positioned over V1, through which a linear electrode array carrying an optical fiber was lowered into cortex; the red glow marks the illuminated volume at the fiber tip. In separate sessions, electrical stimulation was delivered through a monopolar tungsten electrode lowered through the same chamber. The animal viewed stimuli on a projector screen while eye position was monitored continuously with an infrared eye tracker. **(B)** Detection task. Each trial began with fixation on a central spot for 500–1000 ms, followed by a stimulation interval of up to 500 ms containing either a visual stimulus (a local contrast change), optogenetic stimulation (200 ms), electrical stimulation (200 ms), or no stimulus (catch trial). In the response window the animal reported the presence or absence of a stimulus with a saccade to one of two targets; the correct report was left “present” on stimulation trials and right “absent” on catch trials. Blue, red and green denote visual, optogenetic and electrical stimulation respectively in every panel of this figure, including the session-series, correlation and psychometric panels (C–K). **(C)** Detection performance per recording for Monkey G. Left, sensitivity d′ on visual (V), optogenetic (O) and electrical (E) sessions; middle, hit rate; right, false-alarm rate. Each point is one session and horizontal bars mark the mean. n = 67 visual, 81 optogenetic and 34 electrical sessions. **(D)** As in C, for Monkey C (n = 34 visual, 88 optogenetic, 40 electrical recordings). **(E)** Performance across the full series of recordings for Monkey G. Top, d′ per recording; bottom, criterion c per recording, plotted against session number for visual (blue), electrical (green), and optogenetic (orange) sessions. Dotted lines mark d′ = 0 and c = 0. **(F)** Relationship between visual and optogenetic performance measured on the same day in Monkey G. Top, optogenetic d′ against visual d′ (r = 0.22, p = 0.4, n = 16 days); bottom, optogenetic criterion c against visual criterion c (r = 0.84, p = 4 × 10⁻⁵, n = 18 days). Each point is one day, lines are least-squares fits, and r and p are Pearson correlation coefficients. **(G)** As in E, for Monkey C. **(H)** As in F, for Monkey C (d′: r = 0.28, p = 0.4; criterion c: r = 0.15, p = 0.7; n = 10 days for both). **(I)** Sensitivity as a function of stimulation strength for Monkey G. d′ is plotted against visual contrast change (blue, lower axis), optical irradiance (orange, upper axis) and injected current (green, lowest axis), with the three axes aligned so that each curve can be read against its own units. Points are means across sessions and shaded bands indicate 68% bootstrap confidence intervals. **(J)** As in I, for Monkey C. **(K)** Hit rate versus false-alarm rate for Monkey G (top) and Monkey C (bottom) during visual (blue), optogenetic (orange), and electrical (green) stimulation. Each point represents one recording. Lines show separate linear fits for each modality.

In contrast, optogenetic sensitivity was absent across experiments, averaging 0.094 d′ in Monkey G (95% CI [0.019, 0.168]) and −0.069 in Monkey C ([−0.153, 0.014]). The optogenetic sensitivity distribution was weakly shifted above zero in Monkey G (median d′ = 0.068, corrected p = 0.027) but did not differ significantly from zero in Monkey C (median d′ = −0.113, p = 0.103).

Consistent with the sensitivity findings, hit and false-alarm rates characterized the differences between conditions. Mean visual hit and false-alarm rates were 47.7% and 26.6% in Monkey G, compared with 51.9% and 10.4% in Monkey C. Under electrical stimulation, corresponding rates were 60.5% and 14.8% in Monkey G, and 62.1% and 20.1% in Monkey C. Under optogenetic stimulation, hit and false-alarm rates were close together: 31.0% and 27.9% in Monkey G, and 10.4% and 11.3% in Monkey C (Fig. 1K). Across recordings, optogenetic hit and false-alarm rates were positively correlated in both animals (r = 0.62 and 0.75, respectively; both p < 0.001). No visual or electrical hit–false-alarm correlation survived correction.

We next examined whether performance changed over the recording period (20 months in monkey G; 9 months in monkey C), subject to learning effects^30^ (Fig. 1I & J). Visual sensitivity declined in Monkey C (Spearman ρ = −0.49, p = 0.021), whereas no other sensitivity–time correlation survived correction. Response criterion became less conservative over time during visual recordings in Monkey G (ρ = −0.67, p < 0.001); no other criterion–time relationship was significant.

To assess whether visual and optogenetic performance covaried across days, we compared daily means on dates containing both conditions (Fig. 1F & H). Sensitivity was not significantly correlated between conditions in either animal (Monkey G: r = 0.22, 16 days; Monkey C: r = 0.28, ten days; both p = 1.0). Criterion, however, covaried strongly between visual and optogenetic conditions in Monkey G (r = 0.84, p < 0.001), but not in Monkey C (r = 0.15, p = 1.0). Mean criterion was positive in both conditions, indicating an overall conservative bias: visual and optogenetic values were 0.36 and 0.57 in Monkey G, and 0.62 and 1.29 in Monkey C.

Finally, we examined whether detection sensitivity is influenced by stimulation strength. As expected, d′ increased with visual contrast and electrical current in both animals (Fig. 1 E & G). Across the stimulus levels, visual contrast was positively associated with d′ in Monkey G (Spearman ρ = 0.91, p < 0.001) and Monkey C (ρ = 0.92, p = 0.002). Electrical current showed corresponding positive associations (Monkey G: ρ = 0.94, p = 0.050; Monkey C: ρ = 0.93, p = 0.027). For optogenetic stimulation, the LED curve in Monkey G showed a small increase of 0.31 d′ between the lowest and highest tested irradiances, although the level-wise correlation did not reach significance (ρ = 0.90, p = 0.167). In Monkey C, sensitivity remained near zero across the irradiance levels (ρ = −0.50, p = 0.450). Thus, optogenetic stimulation supported only weak detection in Monkey G and no reliable detection in Monkey C, despite clear visual and electrical detection in both animals.

### *Optogenetic stimulation activates all laminar compartments near-*simultaneously, unlike visual stimulation

Given the absence of reliable phosphene detection from optogenetic stimulation, it is essential to verify that V1 indeed was driven during stimulation. In short, our results demonstrate that optogenetics drove V1 strongly and therefore absence of electrophysiological activity cannot account for the behavioral finding. An example recording in Monkey G illustrates the visually and optogenetically evoked multi-unit activity (MUA) from the same electrode position during the detection task (Fig. 2A). The visual current source density (CSD) revealed an early sink within the first 50 ms after stimulus onset, coinciding with short-latency MUA and providing the reference for identifying layer 4C. In contrast, epidural LED stimulation evoked a pronounced transient followed by sustained activity across multiple contacts, with repeated entrained modulation during the 60 Hz stimulation train.

**Figure 2.**
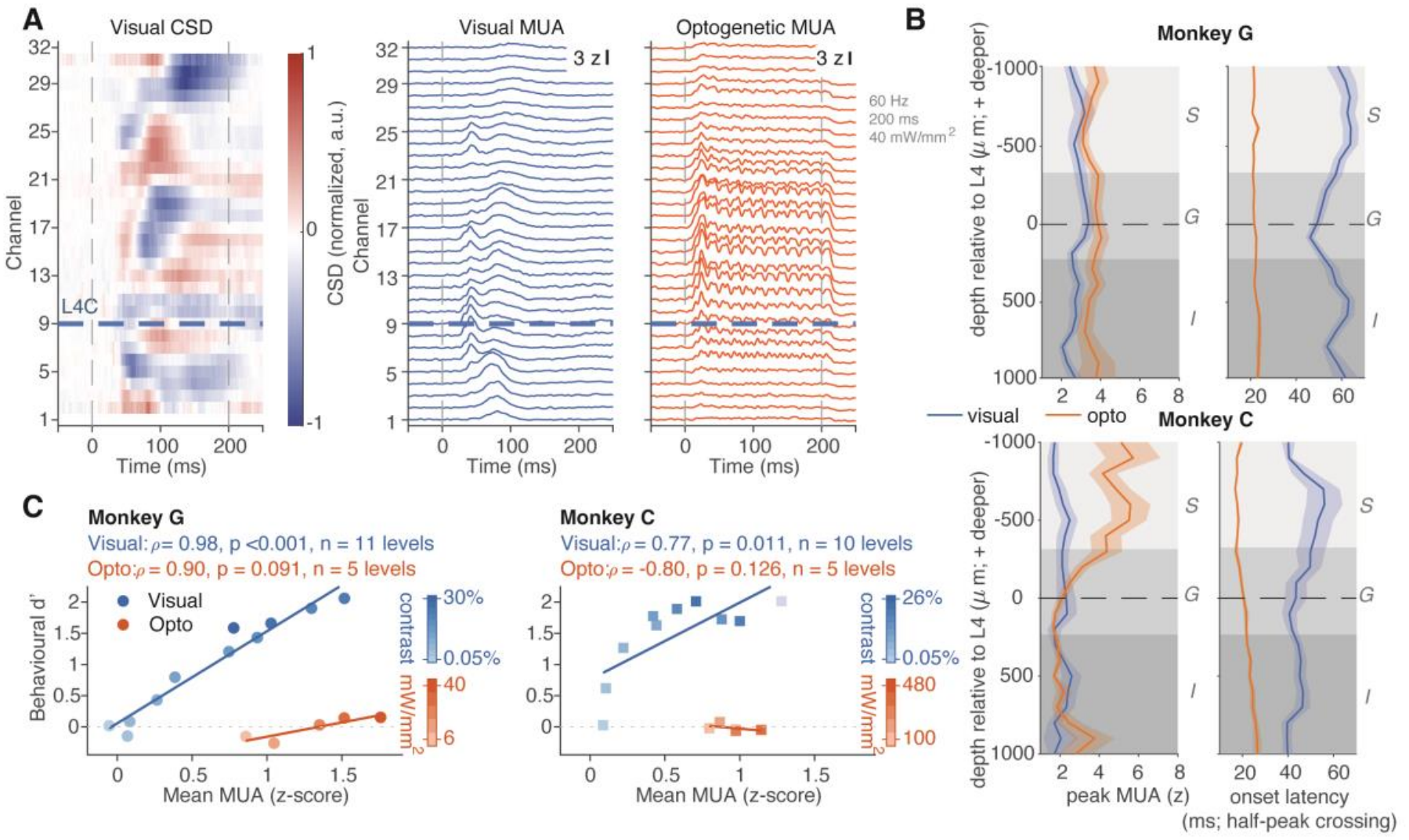
Laminar profile of visually and optogenetically evoked activity in V1 and its relation to behavioral sensitivity. **(A)** Example recording from Monkey G, session 20250516. Left, current source density (CSD) derived from the visual response across the 32 contacts, normalized and shown on a common scale (blue, sinks; red, sources); the horizontal dashed line marks the contact assigned to layer 4C. Middle and right, multi-unit activity (MUA) on each contact for visual and optogenetic stimulation, z-scored to the pre-stimulus baseline; vertical dashed lines mark stimulus onset and offset (0 and 200 ms) and the vertical bar denotes 3 z. Channel number increases towards the cortical surface. **(B)** Laminar profiles of response magnitude and timing for Monkey G (top) and Monkey C (bottom). Left, peak MUA (z) as a function of depth relative to the layer 4C boundary (positive values deeper); right, response onset latency, taken as the half-peak crossing. Blue, visual; orange, optogenetic. Lines are means across recordings and shaded bands show ± 1 SEM. Gray bands and the italic letters mark the supragranular (S), granular (G) and infragranular (I) compartments, and the dashed line marks the layer 4C boundary at 0 µm. **(C)** Behavioral sensitivity against evoked activity for Monkey G (left) and Monkey C (right). Each point is one stimulus level: behavioral d′ from the detection task plotted against mean MUA (z) measured over 0 to 100 ms from stimulus onset on responsive contacts (z>=1). Marker shading encodes stimulus strength, as shown by the color bars (visual contrast from 0.05% to 30% and irradiance from 6 to 40 mW/mm² for Monkey G, and 0.05% to 26% and 100 to 480 mW/mm² for Monkey C). Lines are least-squares fits and ρ and p are Spearman rank correlations across levels. Visual: ρ = 0.98, p < 0.001, n = 11 levels (Monkey G); ρ = 0.77, p = 0.011, n = 10 levels (Monkey C). Optogenetic: ρ = 0.90, p = 0.091 (Monkey G); ρ = −0.80, p = 0.126 (Monkey C); n = 5 levels in both animals.

We next compared response magnitude and half-peak latency across recordings, referencing depth to the identified layer 4C contact (Fig. 2B). Optogenetic stimulation drove all cortical compartments near-simultaneously, with half-peak latencies shorter than visual responses in every compartment of both animals. In Monkey G, visual latencies were 58.3 ± 2.5 ms supragranularly, 50.4 ± 2.0 ms granularly and 58.4 ± 2.6 ms infragranularly, compared with 21.8 ± 0.5, 21.8 ± 0.4 and 23.1 ± 0.5 ms under optogenetic stimulation. In Monkey C, corresponding visual latencies were 49.1 ± 4.4, 43.8 ± 4.0 and 45.1 ± 1.8 ms, compared with optogenetic latencies of 18.0 ± 0.4, 20.1 ± 0.6 and 23.0 ± 0.5 ms. All visual–optogenetic latency comparisons survived correction (all p = 0.002).

Response magnitude varied across compartments and conditions. In Monkey G, visual peak MUA averaged 2.50 ± 0.23 z supragranularly, 3.02 ± 0.25 z granularly and 2.41 ± 0.18 z infragranularly. Optogenetic responses were larger, averaging 3.17 ± 0.27, 3.64 ± 0.32 and 3.19 ± 0.31 z, respectively, although none of the differences of visual vs optogenetic magnitude comparisons were significant. Within each condition, granular responses exceeded infragranular responses in paired recording-level comparisons (both p = 0.004).

In Monkey C, visual response magnitudes were relatively similar across compartments: 1.88 ± 0.18 z supragranularly, 2.07 ± 0.33 z granularly and 1.91 ± 0.23 z infragranularly. Under optogenetic stimulation, the activation profile was more pronounced superficially, with responses of 4.32 ± 0.51, 2.26 ± 0.18 and 1.76 ± 0.09 z, respectively. Supragranular optogenetic responses exceeded visual responses (p = 0.048), whereas granular and infragranular visual–optogenetic comparisons were nonsignificant. No within-condition magnitude comparison between compartments survived correction in Monkey C. All values are means ± SEM across recordings, and all reported p-values are Holm-corrected. Therefore, overall, optogenetics drove V1 responses equally strong as a visual stimulus. Yet, unlike visual stimulation, the optogenetic drive reached cortical layers at the same time.

### *Evoked MUA is associated with visual sensitivity but does not consistently* predict optogenetic detection

A long-standing aim of visual cortex neurophysiology is to identify perceptual markers in neural responses and it is debated how much perceptual signaling exists in V1^31–34^. In order to delineate the existence of such signals, in our dataset, we first examined the relationship between evoked MUA and behavioral sensitivity across visual and optogenetic stimulus levels (Fig. 2C). During visual stimulation, greater MUA was associated with higher behavioral d′ in both animals (Monkey G, ρ = 0.98, p < 0.001, 11 levels; Monkey C, ρ = 0.77, p = 0.011, ten levels). Increasing visual contrast was associated with higher behavioral sensitivity (ρ = 0.91 in both monkeys) and greater MUA (Monkey G, ρ = 0.88; Monkey C, ρ = 0.93; all p ≤ 0.005).

Under optogenetic stimulation, despite eliciting strong neural responses, behavioral sensitivity was low, with no apparent relationship between the two. In Monkey G, the correlation between MUA and d′ was positive but did not reach significance (ρ = 0.90, p = 0.091); in Monkey C, it was negative and nonsignificant (ρ = −0.80, p = 0.126). The irradiance was also positively associated with MUA in Monkey G (Spearman ρ = 1.00, p = 0.050), whereas its association with behavioral sensitivity did not reach significance (ρ = 0.90, p = 0.167). In Monkey C, neither relationship was significant across the stimulation levels (MUA: ρ = 0.70, p = 0.467; behavioral sensitivity: ρ = −0.50, p = 0.467). Across the tested levels, optogenetically evoked MUA was therefore not consistently accompanied by improved detection, whereas visual MUA covaried strongly with behavioral sensitivity.

### *Visual responses differ between hit and miss trials across cortical* compartments, whereas optogenetic responses show no significant separation

To further delineate the perceptual state from neural responses, we compared average MUA on hit and miss trials across laminar compartments (Fig. 3). Under optogenetic stimulation, both outcomes were accompanied by evoked activity, but no significant hit–miss cluster was detected in any compartment in either animal during the 0–200 ms analysis window. In Monkey G, the time-averaged hit-minus-miss difference ranged from 0.007 to 0.010 z across compartments; in Monkey C, it ranged from 0.010 to 0.047 z. None of these differences were significant across the three compartments (all p = 1.0). In contrast, during visual stimulation, MUA was greater on hit than miss trials in all three compartments, as expected ^35^. In Monkey G, significant positive clusters extended from 31 to 200 ms in the supragranular compartment (p < 0.001), 27 to 157 ms in the granular compartment (p < 0.001), and 32 to 136 ms in the infragranular compartment (p = 0.002). In Monkey C, significant clusters occurred from 37 to 96 ms supragranularly (p = 0.007), 32 to 138 ms granularly (p < 0.001), and 34 to 113 ms infragranularly (p = 0.002).

**Figure 3.**
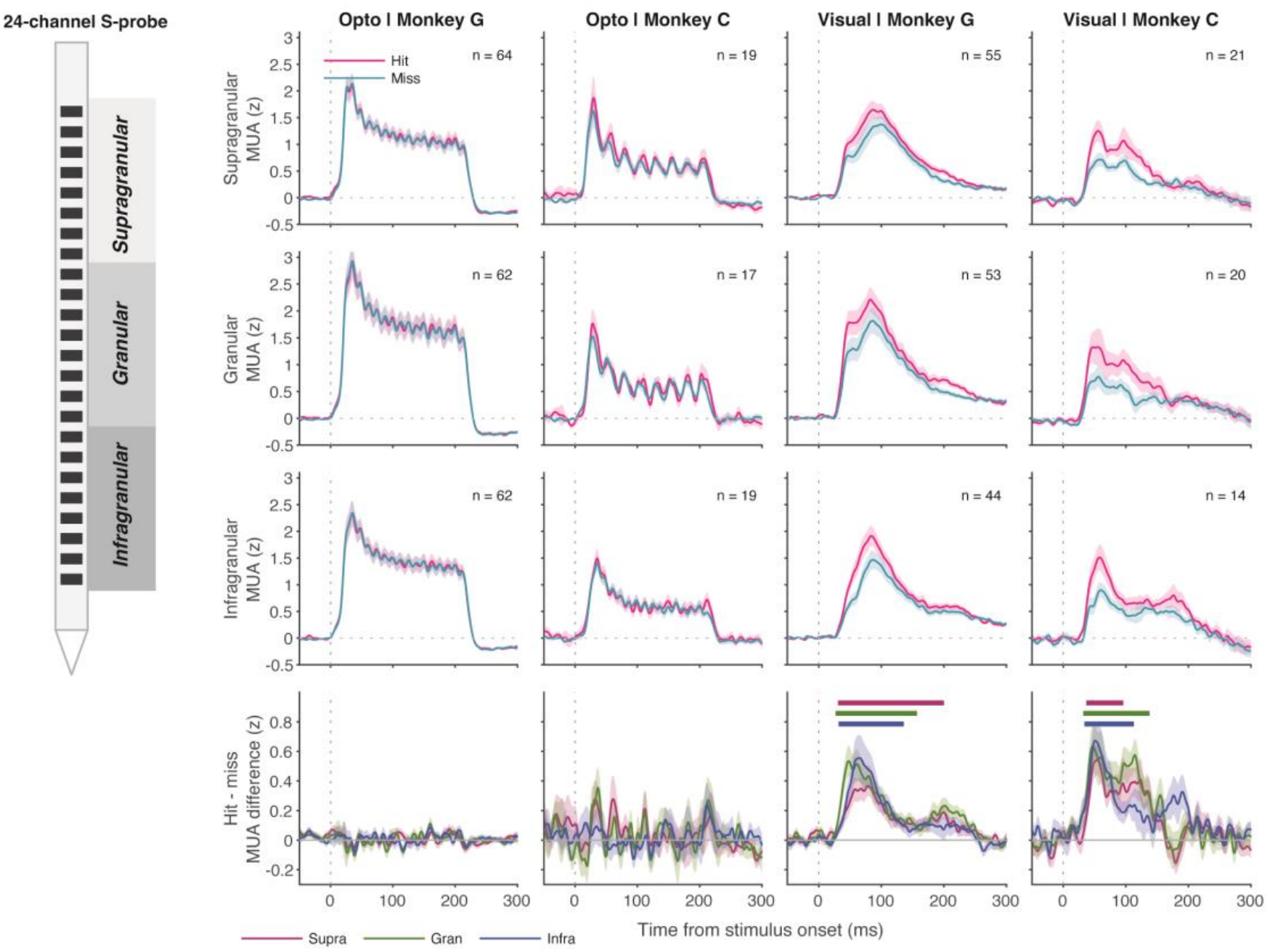
Laminar multi-unit activity on hit and miss trials during optogenetic and visual detection. **(A)** Electrode and compartment assignment. Contacts of the 32-channel S-probe (75 µm spacing) were assigned to supragranular, granular and infragranular compartments relative to the layer 4C contact, identified from the visual current source density and MUA onset latency of each penetration. **(B)** Mean MUA on hit (pink) and miss (teal) trials, z-scored to the pre-stimulus baseline. Columns, condition and animal: optogenetic stimulation in Monkey G and Monkey C, visual stimulation in Monkey G and Monkey C. Rows 1–3, supragranular, granular and infragranular compartments; traces are means across recordings with shaded bands showing ± 1 SEM and n given in each panel (optogenetic Monkey G, 64/62/62; optogenetic Monkey C, 19/17/19; visual Monkey G, 55/53/44; visual Monkey C, 21/20/14 for supragranular/granular/infragranular). Dotted vertical lines mark stimulus onset. Bottom row, the hit-minus-miss difference for the three compartments (purple, supragranular; green, granular; blue, infragranular). Horizontal bars above the traces mark epochs in which the difference departs significantly from zero (cluster-based permutation test, p < 0.05, Bonferroni-corrected across the four columns). Significant epochs occured only in the visual columns; under optogenetic stimulation no epoch survived correction in either animal.

The visual hit–miss separation was also present when activity was averaged over the full 0– 200 ms window. In Monkey G, hit-minus-miss differences were 0.179 z supragranularly, 0.251 z granularly and 0.228 z infragranularly (all p < 0.001). Corresponding differences in Monkey C were 0.275, 0.357 and 0.254 z (p < 0.001 for all). This separation did not simply follow from hits occurring at higher contrasts: computed within individual contrast levels, the hit-minus-miss difference remained positive in all three compartments in both animals (Monkey G: 0.050, 0.074 and 0.050 z supragranularly, granularly and infragranularly; Monkey C: 0.163, 0.212 and 0.117 z), reaching significance in the granular compartment of both (p = 0.012 and 0.007). Under optogenetic stimulation, by contrast, the hit-minus-miss difference was statistically equivalent to zero in all three compartments of both animals (|difference| ≤ 0.041 z) and showed no dependence on irradiance (ρ < 0.1, all p ≥ 0.48). Thus, visual detection was accompanied by the expected separation of hit and miss response amplitudes across cortical compartments, whereas no significant separation was detected under optogenetic stimulation despite clear evoked responses.

### *V1 activity carries a more consistent choice-related signal during visual than* optogenetic detection

Whereas the previous analysis examined hits vs miss representations on average, we reasoned that trial-by-trial fluctuations may be more sensitive to reveal fine information about perceptual processing. Choice probability (CP) quantifies how well an ideal observer can predict the animal’s behavioral choice on a single trial from the response of one recording site, while the sensory stimulus is held fixed^34,36^ (Fig. 4). In V1, a comparable visual detection study to ours has demonstrated the presence of weak but significant CP ^37^. We thus aimed to reproduce this finding for visual stimulation and compare it to optogenetic conditions.

**Figure 4.**
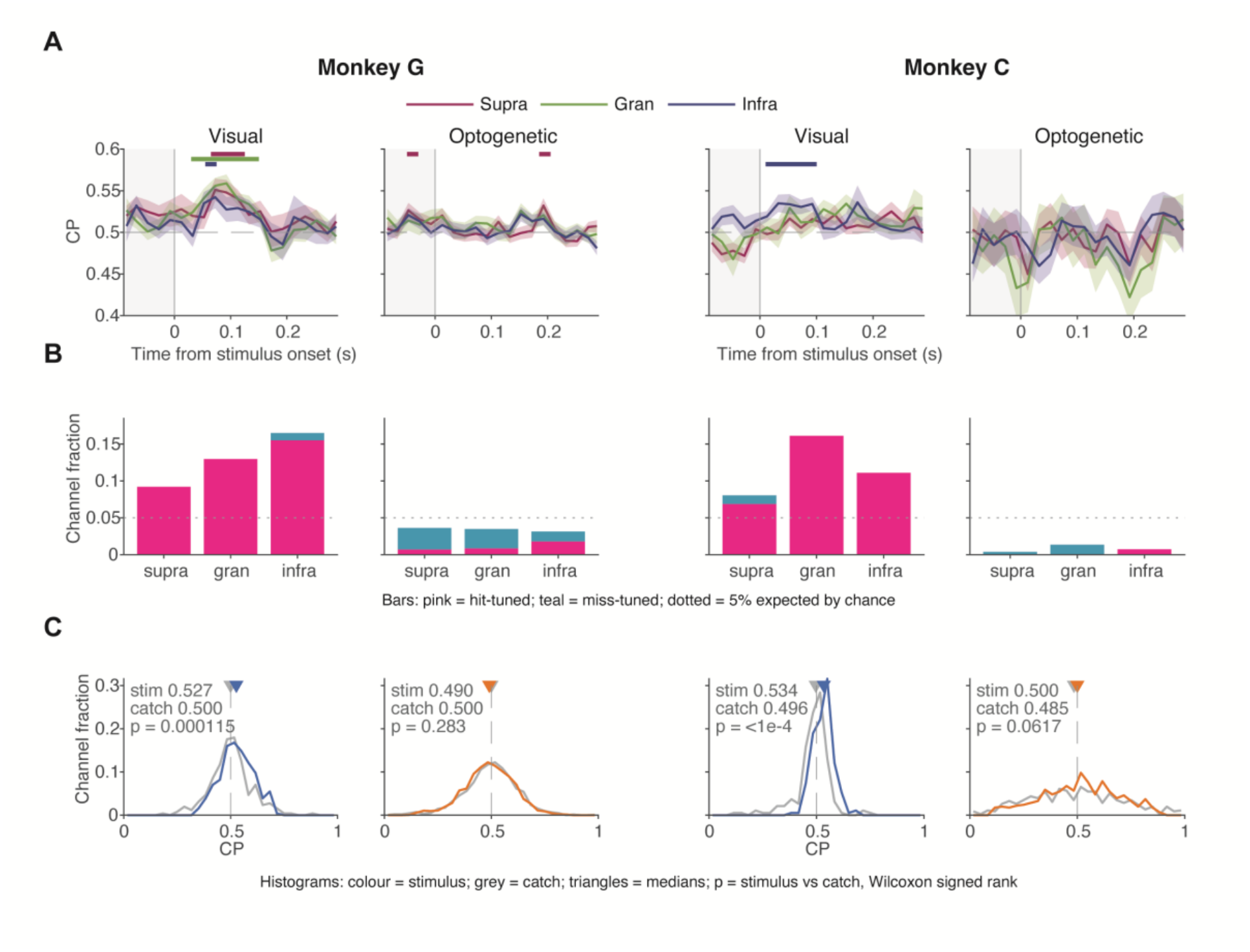
Choice probability by cortical layer, visual versus optogenetic detection, in two monkeys. Columns pair each animal’s visual and optogenetic blocks (Monkey G left, Monkey C right); all panels in a row share axes. **(A)** CP time course per layer, recording level. Each trace is the mean across recordings of that recording’s layer-mean CP (hits vs misses, stimulus trials only), shaded ± s.e.m. across recordings; supragranular purple, granular green, infragranular blue. Points are 20 ms windows stepped 5 ms, averaged in groups of four for display (20 ms effective step); all statistics run on the unbinned traces. Gray shading marks the pre-stimulus baseline (−100 to 0 ms), dashed line chance (CP = 0.5). Colored bars above the traces mark windows belonging to a cluster with p < 0.05. Channels contributing per layer: Monkey G visual 76/77/103, optogenetic 550/229/603; Monkey C visual 87/31/72, optogenetic 250/73/136 (supra/gran/infra). In Monkey G, visual CP rose above chance in all three layers: granular 30–150 ms (p = 2.0 × 10⁻⁴), supragranular 65–125 ms (p = 0.0016), infragranular 55–75 ms (p = 0.044). No optogenetic cluster fell in the stimulus-evoked epoch; the two optogenetic clusters that reached p < 0.05 were supragranular and lay at −50 to −30 ms (p = 0.031, i.e. before the stimulus) and 185–205 ms (p = 0.015). In Monkey C, visual CP rose infragranularly 10–100 ms (p = 0.017) and no optogenetic cluster reached p < 0.05. **(B)** Fraction of channels with significant CP, by layer. Stacked bars give the fraction of all channels in a layer whose full-trial CP differed from 0.5 at p < 0.05 (per-channel permutation over shuffled hit/miss labels), split into hit-tuned (pink, CP > 0.5) and miss-tuned (teal, CP < 0.5). The dotted line at 0.05 is the fraction expected under the null by construction, since significance is defined at α = 0.05. Visual bars exceed it in every layer of both animals (Monkey G 9.2 / 13.0 / 15.5% hit-tuned, supra/gran/infra; Monkey C 6.9 / 16.1 / 11.1%), whereas every optogenetic bar lies at or below chance (Monkey G totals 3.6 / 3.5 / 3.1%; Monkey C 0.4 / 1.4 / 0.7%). **(C)** Distribution of full-trial CP, stimulus versus catch trials. Channel-wise CP on stimulus trials (modality color: visual blue, optogenetic orange) overlaid on CP computed from the same channels on catch trials (gray), identical bins (0–1 in 30 bins). Triangles mark the two medians, printed in each panel with the two-sided Wilcoxon signed-rank p for the paired stimulus-versus-catch difference. Monkey G: visual median 0.527 vs 0.500 catch, p = 1.2 × 10⁻⁴, n = 256 channels (25 recordings); optogenetic 0.490 vs 0.500, p = 0.28, n = 1363 of 1382 channels (81 recordings). Monkey C: visual 0.534 vs 0.496, p = 1.4 × 10⁻¹¹, n = 190 (14 recordings); optogenetic 0.500 vs 0.485, p = 0.062, n = 422 of 459 (66 of 88 recordings; the remainder had no CP or no active channel).

As expected, the aligned CP time courses revealed temporally localized visual choice-related activity (Fig. 4A). In Monkey G, CP exceeded 0.5 in the granular compartment from 30 to 150 ms after stimulus onset (p < 0.001), in the supragranular compartment from 65 to 125 ms (p = 0.001), and in the infragranular compartment from 55 to 75 ms (p = 0.043). In Monkey C, a significant visual cluster occurred in the infragranular compartment from 10 to 100 ms (p = 0.016); no supragranular or granular cluster reached significance. In contrast, no significant optogenetic cluster was detected in any compartment in Monkey C. In Monkey G, optogenetic stimulation was associated with two significant supragranular CP clusters: one before stimulus onset, from −50 to −30 ms (p = 0.031), and one around stimulation offset, from 185 to 205 ms (p = 0.015). No significant cluster occurred in the granular or infragranular compartments.

Consistent with these results, significant channel-level CP occurred more frequently during visual than optogenetic stimulation (Fig. 4B). Under visual stimulation, 34 of 256 channels in Monkey G (13.3%) and 20 of 190 channels in Monkey C (10.5%) had significant raw CP. Almost all were hit-tuned: 33 of 34 channels in Monkey G and 19 of 20 in Monkey C. These channels occurred in 9 of 25 and 8 of 14 recordings, respectively. Under optogenetic stimulation, significant CP was found in 47 of 1,382 channels in Monkey G (3.4%; 17 hit-tuned and 30 miss-tuned) and 3 of 459 channels in Monkey C (0.7%; one hit-tuned and two miss-tuned). Both optogenetic fractions were below the nominal 5% reference associated with the per-channel significance threshold.

During visual stimulation, channel-level CP distributions were shifted towards higher activity on hit trials. Median stimulus CP was 0.527 in Monkey G and 0.534 in Monkey C, compared with catch-trial medians of 0.500 and 0.496, respectively (Fig. 4C). Stimulus and catch CP differed in both animals in paired channel-level comparisons (Monkey G, p < 0.001, 256 channels from 25 recordings; Monkey C, p < 0.001, 190 channels from 14 recordings). Across recording sessions, visual stimulus CP differed from 0.5 in both animals (Monkey G, p = 0.008; Monkey C, p = 0.009).

Optogenetic stimulation showed a markedly different pattern. Median raw stimulus CP was 0.490 in Monkey G and 0.500 in Monkey C, compared with catch-trial medians of 0.500 and 0.485, respectively. Neither animal showed a significant stimulus–catch difference at the channel level (Monkey G, p = 0.283, 1,363 paired channels; Monkey C, p = 0.061, 422 paired channels). Recording-level stimulus CP also did not differ significantly from 0.5 (Monkey G, p = 0.454, 81 recordings; Monkey C, p = 0.522, 66 recordings). Thus, while our visual results confirm the high sensitivity of our approach to detect visually related choice signals, it did not reveal an equivalent for optogenetic stimulation. Therefore, the presence of strong optogenetic activity in our V1 recordings proofed inadequate for translating into perceptually relevant signals. We therefore wondered to what extent optogenetic signals deviate from visual activation.

### *Optogenetic activity departs from visually evoked trajectories in the V1 visual* subspace; closer trajectories tend to be better detected

We reasoned that the limiting factor for optogenetics might be the pattern of the evoked activity across the columnar circuit, and how that pattern unfolds in time, that is, its trajectory through population state space, more than its magnitude. Over a trial, the joint activity of a recorded population traces a trajectory in a state space whose axes are the recording channels^38^, and stimulus-evoked activity usually occupies only a few dimensions, whose geometry constrains what the activity can represent and how other areas can read it^39^. Natural population patterns lie in a low-dimensional subspace set by the underlying circuit^40^, and V2 is related to only a small subset of V1 population patterns, a communication subspace, so V1 activity outside it may be poorly relayed however large it is^41^. In mouse V1, the population dynamics following optogenetic stimulation of orientation-selective ensembles predicted behavior and resembled the natural representation of the visual stimulus^42^.

We therefore asked whether the V1 population response evoked by optogenetic stimulation follows the trajectory that a visual stimulus evokes (hereafter, the canonical visual trajectory), and whether its similarity to this trajectory relates to how well the optogenetic stimulation is detected. To answer these questions, we defined for each recording session the subspace occupied by the responses to visual stimulation, using principal component analysis (see Methods). We then projected the responses to visual and to optogenetic stimulation onto this subspace, compared the geometry of the two trajectories, and related their similarity to detection performance.

Across recordings, visual and optogenetic stimulation followed different trajectories. Figure 5A shows an example session. Projected onto the visual subspace, the two responses differed in their time course (Fig. 5B and C). On visual hits and visual errors, PC1 to PC3 followed similar trajectories, which indicates that the response to the same stimulus is similar whether a phosphene is reported. This was not the case for optogenetic stimulation, where activity was similar in the first dimension but ran in the opposite direction in the second. To quantify these observations across sessions, we computed for each session and component the correlation between the trajectories of visual hits and visual errors, and between the trajectories of visual hits and optogenetic hits (Fig. 5D and E). Across sessions, optogenetic trajectories tended to be correlated in the first dimension, anti-correlated in the second, and on average uncorrelated in the third.

**Figure 5.**
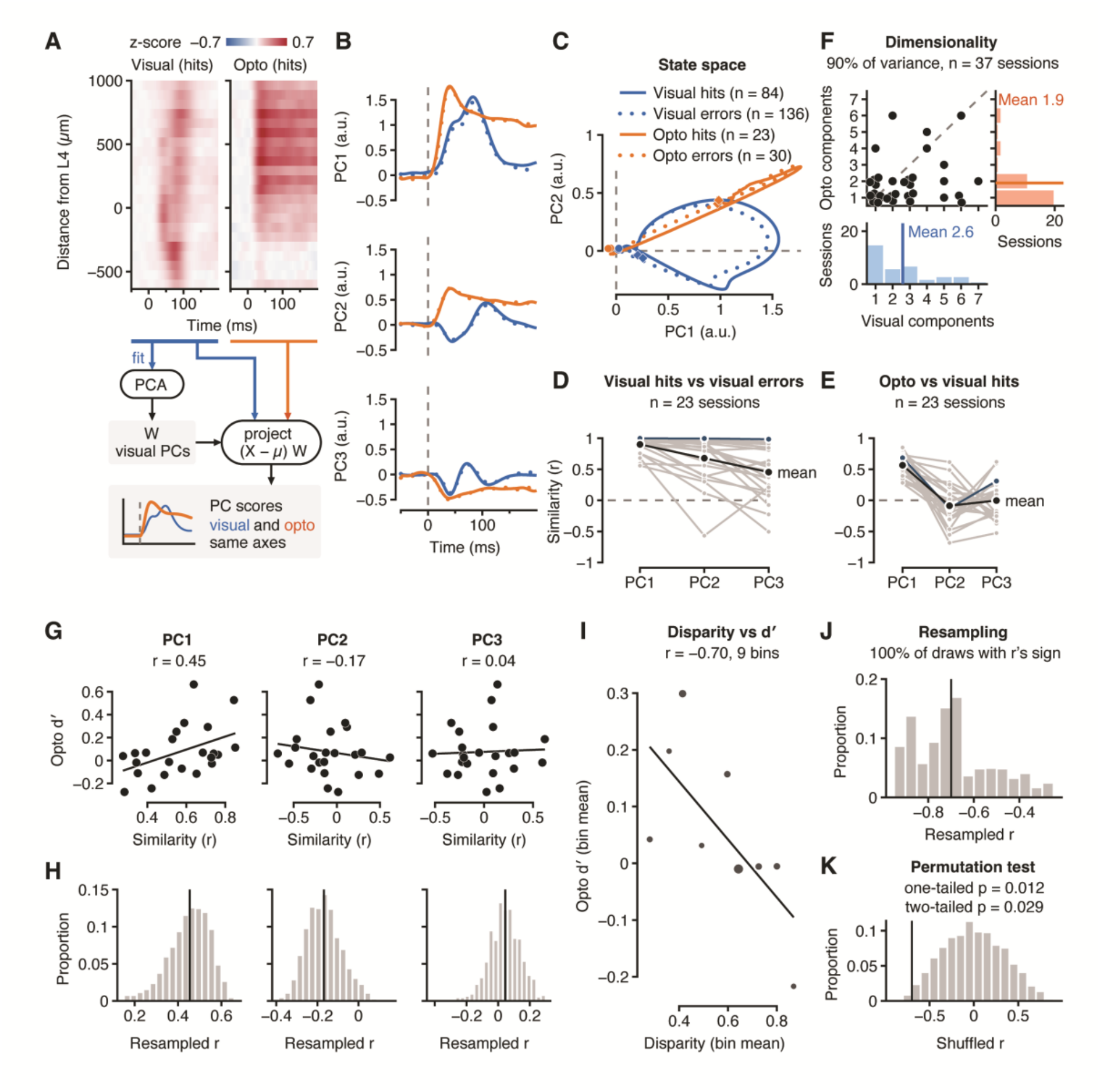
Optogenetically evoked V1 population activity departs from the canonical visual trajectory, decreasing the probability of detecting a phosphene. **(A)** Trial-averaged MUA (z-score) by depth relative to layer 4 for an example session and schematic of PCAs, shortly, PC-eigenvector from visual stimulation conditions where estimated and afterwards, visual and optogenetic stimulation where projected to these coordinates. **(B)** Projections of the same session onto PC1 to PC3 of the visual-hit response. Solid lines, hits; dotted lines, errors. **(C)** The same trajectories in the PC1-PC2 plane. Circle, start (–50 ms); square, end; open markers, errors. **(D)** Pearson correlation over time between visual hit and visual error trajectories, per component. Gray, individual sessions (n = 23); black, mean; blue, example session. **(E)** Same as D, for optogenetic versus visual hits, averaged over the optogenetic conditions of each session. **(F)** Number of principal components needed to explain 90% of the variance of the visual and optogenetic trial-averaged response; one dot per session (n = 37), marginal histograms with means at the axis. **(G)** Session-average opto-visual similarity against session-average d′, per component. **(H)** Distribution of the correlation in G over 1,000 random subsets of 70% of the sessions; vermillion line, observed correlation of all sessions. **(I)** Procrustes disparity against d′ for all optogenetic conditions (n = 47), averaged in 10 equal-width disparity bins (bins with at least 2 conditions; marker area, conditions per bin). **(J)** As H, for the correlation in I, subsampling the populated bins. **(K)** Permutation distribution of the correlation in I (d′ shuffled across bins, 1,000 permutations); vermillion line, observed value.

We next asked whether the number of dimensions considered was enough to represent the visual subspace, by estimating how many dimensions would be necessary to characterize the responses to optogenetic and to visual stimulation. For each session and stimulation condition we calculated the number of components needed to represent 90% of the variance. Both responses were low-dimensional, with 2 to 3 components necessary on average for visual stimulation and 1 to 2 for optogenetic stimulation (Fig. 5F).

Finally, we asked whether detection depends on the evoked activity following the visual trajectory. For each session we correlated the mean d′ with the mean correlation between the canonical visual trajectory (visual hits) and optogenetic hits. Only the first component showed a modest correlation (Fig. 5G and H). To take the shape of the trajectory across all dimensions into account simultaneously, we also calculated the Procrustes disparity, which compares the joint three-dimensional shape of the trajectories. Sessions with lower disparity, that is with a trajectory closer in shape to the visual one, had higher d′ (Fig. 5I–K). Thus, optogenetic stimulation drove V1 strongly but along a trajectory that departed from the visual one, and the closer it came to that trajectory, the better it was detected, suggesting that how V1 activity unfolds, rather than how much of it is evoked, limits its conversion into perception.

## Discussion

Optogenetic stimulation of macaque V1 produced large multiunit responses across contacts and cortical compartments, yet detection sensitivity remained far below that obtained with visual or electrical stimulation in the same animals and task. The dissociation was not absolute, Monkey G showed weak but significant optogenetic sensitivity across recordings, and sensitivity rose slightly with LED irradiance, although this trend did not reach significance. The results therefore do not establish that optogenetic stimulation never produced a percept, rather that the activity it produced did not support detection efficiently across experiments. Both animals performed the task and reported visually and electrically evoked activity with the same response and the same criterion, so the failure was specific to the optogenetic condition rather than general to the preparation or to the animals’ engagement. Similarly, learning effects, which have been reported in the context of electrical microstimulation in macaques ^30^ and more broadly in human visual prosthetics for learning to use artificial percepts^43,44^ did not seem to contribute to the effects we observed (Figure 1I & J).

Insufficient viral expression is an important explanation to consider; however, the MUA results argue against its strongest form. Optogenetic stimulation evoked short-latency responses that were sustained through illumination (Fig 2A), so the preparation supported effective control of local cortical activity. Further support comes from expression under hSyn control across laminar compartments that we previously observed in another animal^18^. Yet, without histology from the current animals, the density, cell-type specificity and spatial extent of expression remain unknown, and these vary widely across primate preparations^12,13,45^.

Insufficient light is another unlikely explanation. The preparations that have produced behavioral effects in macaque V1 operate well below the range used here: Li et al.^22^ evoked retinotopically accurate saccades at irradiances as low as 0.03 mW/mm², against 6–40 mW/mm² at our epidural LED and 100–480 mW/mm² at our intracortical fiber. That comparison cannot separate the contribution of the opsin from expression, delivery and task differences, but it places the limitation somewhere other than delivered power. Similarly, excessive drive does not readily explain the weak optogenetic detection. Sustained optogenetic stimulation can push ChR2-expressing neurons into depolarization block, silencing the cells instead of activating^46^. If this happened at higher irradiances, MUA would level off or fall as irradiance increased. Instead, MUA increased with irradiance across the whole tested range in both animals. The rise was monotonic in Monkey G and went the same way in Monkey C. Moreover, optogenetically evoked MUA matched visually evoked responses, which also argues against over-stimulation and response magnitude was therefore not a useful predictor of detection. Rather than how many neurons are driven it may help then to ask which. Andrei et al.^24^ showed how added optogenetic activity improved visual detection only when the light drove cells sharing the orientation preference of the visual stimulus, and the same amount of activation gave no benefit when their preferences differed.

Another characteristic of visual stimulation is the laminar activity pattern it evokes, which optogenetic stimulation did not reproduce. Optogenetic half-peak latencies were shorter in every laminar compartment of both animals, and in Monkey G the granular lead seen during visual stimulation was reduced (Fig. 2B), so optogenetic stimulation bypassed part of the visual recruitment sequence. Sanzeni et al.^47^ showed that optogenetic input reshuffles visual responses in mouse and monkey V1, producing heterogeneous increases and decreases through excitation–inhibition interactions, with strong local inhibitory feedback offsetting the mean input while individual responses change substantially. Such a normalization mechanism has been demonstrated previously and might contribute to what we observed^16^.

Choice-related activity shows the same dissociation between visual and optogenetic conditions at the level of single trials. Visual stimulation produced significant hit–miss differences across compartments and small but consistent CPs, in accordance with previous literature^48–51^. Under optogenetic stimulation no hit–miss cluster survived correction, and recording-level CP did not differ from chance or from catch activity in either animal (Fig 4A, B). A CP near chance arises either when the evoked signal is not separable from ongoing activity on single trials, or when it is separable and not used in the decision. CP alone does not distinguish them, because its value depends jointly on the sensitivity of the recorded neurons, the correlations among them and the way the population is pooled^52^. It is therefore useful to understand whether the optogenetically evoked response resembles a visual one, which is what the populational dynamics measured through PCA trajectories measure. If the trajectories indeed carry the encoded information^53,54^ the results suggest that optogenetic responses differ from the canonical sequence of states used to encode visual representations. The dimensionality estimates suggest that the two subspaces are not orthogonal and share dimensions, although further analysis is needed to establish whether the optogenetic subspace lies inside the visual one. That detection was better in the sessions whose first component matched the visual trajectory suggests that phosphenes were more likely to be detected when the general activation pattern of V1 resembled the visual one.

The two animals differed in opsin, light source and illumination geometry, and detection was weak in both; that convergence makes the result less dependent on any single configuration, but the design cannot say which factor would have to change for detection to succeed. Histology is pending, and multiunit activity does not identify the cell types driven. Useful next steps are dedicated optogenetic training and different stimulation patterns within one preparation, and recording downstream, since optogenetic stimulation of V1 will need to drive visual association cortex^18^. These results identify a limitation of the arrangement tested here rather than a general inability of optogenetic V1 activation to support perception. Light drove V1 reliably, although the activity it produced was not read out as a percept.

## Methods

### Animals and surgical preparation

Two adult male rhesus macaques (*Macaca mulatta*; Monkey G, 8 kg; Monkey C, 11 kg) participated in this study. All procedures were reviewed and approved by the cantonal animal ethics board and veterinary office and performed in accordance with Swiss animal protection law. Animals were trained on visual tasks under minimal restraint using a chinrest^55^. Titanium headpost and chamber implants (Rogue Research) were individually fitted from CT and MRI scans^56,57^, and access to V1 was gained through a 13 mm craniotomy over the right occipital cortex. Surgical procedures followed refined anesthesia protocols^58^. No post-mortem histological data were generated, as both animals remain in the colony and in use for ongoing experiments.

### Viral vectors and injection

Two constructs were used: AAV9-CamKIIa-ChrimsonR-mScarlet-KV2.1 (Addgene #124651) and AAV9-hSyn-hChR2(H134R)-EYFP (Addgene #26973), both at a titer of ≥ 1 × 10¹³ vg/mL. The ChR2 construct was diluted 2:1 with sterile PBS to reduce clogging; the ChrimsonR construct was delivered undiluted. Monkey C received both constructs at separate sites within the recording chamber, so that the two opsins were never mixed within a penetration, and Monkey G received ChrimsonR construct. Injections were made in the awake animal and targeted using online physiological identification of the granular input layer.

### Electrophysiological recording

Recordings were made with a 24– or 32-channel linear probe carrying an integrated optic-fiber opening (S-probe, Plexon Inc.), referred to here as the optrode. The probe was 260 µm (24-channel) or 236 µm (32-channel) in diameter. Contacts were spaced 100 µm apart on the 24-channel probe, spanning 2300 µm from the deepest to the most superficial contact, and 75 µm apart on the 32-channel probe, spanning 2325 µm; the first contact lay 580 µm (24-channel) or 640 µm (32-channel) from the tip. Channels were numbered from the tip upwards, so that channel 1 is the deepest contact and channel 24 or 32 the most superficial. The optic fiber (50 µm core, 0.66 NA) opened between channels 16 and 17, which places it at the midpoint of the 32-channel probe and in the upper third of the 24-channel probe. The probe shaft served as the reference electrode.

Probes were placed in a stainless-steel guide tube (23 G, 7 cm) and advanced into V1 with a hydraulic micromanipulator (MO-97A, Narishige). Signals were acquired at 30 kHz with a Blackrock recording system (Blackrock Microsystems; 32-channel Omnetics head stage into a front-end amplifier).

### Signal processing

Multi-unit activity was extracted by band-pass filtering the broadband signal between 300 Hz and 12 kHz followed by full-wave rectification. Local field potentials were extracted by low-pass filtering at 150 Hz. Both MUA and LFP were downsampled to 3000 Hz for all subsequent analysis.

### Laminar assignment

Current source density was computed from the trial-averaged, downsampled LFP as the second spatial derivative of the potential along the electrode array,

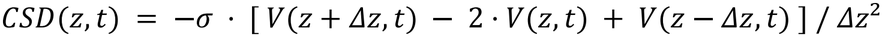

where V is the LFP at depth z, Δz the inter-contact spacing (100 µm) and σ the tissue conductivity set at default to 0.3 S/m ^59^. The earliest large sink is taken as the geniculate input into layer 4C and used as the laminar reference for that penetration. Response latency, estimated per channel from the trial-averaged MUA by fitting a third-degree polynomial and taking the first crossing of 50% of the fitted peak, provided an independent estimate of the input layer.

Channels were then assigned to three laminar compartments relative to the layer 4 reference: granular (the reference channel and the 3 contacts above it, four contacts spanning 400 µm on the 24-channel probe and 300 µm on the 32-channel probe), infragranular (deeper than the granular band) and supragranular (superficial to it) ^60^.

### Optical stimulation

Optogenetic stimulation was delivered either into the neuropil through the optrode’s integrated fiber (Monkey C) or epidurally through a surface-coupled fiber (Monkey G). All trains were 200 ms long at a 50% duty cycle.

In Monkey C, blue light from a 473 nm diode laser (Omicron LuxX) was delivered through the optrode’s 50 µm, 0.66 NA fiber opening at 40 Hz (8 × 12.5 ms pulses), at peak irradiances of 100, 200, 300, 400 and 480 mW/mm². Red light was additionally delivered intracortically in Monkey C using 594 nm red diode laser (Omicron LuxX) over the same irradiance values, the data from two stimulation types were pooled together here. Irradiance was measured before each session at the optrode tip with an integrating-sphere sensor (Thorlabs S145C) and digital power meter (Thorlabs PM100D).

In Monkey G, red light from a 635 nm LED (Prizmatix) was coupled to a 1500 µm, 0.5 NA fiber (Thorlabs) and delivered epidurally at 80 Hz (16 × 6.25 ms pulses), at peak irradiances of 6, 11, 20, 30 and 40 mW/mm². The delivery fiber was attached to the guide tube to place the light source as close to the recording probe as possible, in contact with the dura or with connective tissue overlying it. Irradiance was measured before each session at the fiber tip with a photodiode power sensor (Thorlabs S120C).

Pulse frequency varied across the dataset. Blue stimulation was most often delivered at 40 Hz and red at 80 Hz, and a small subset of sessions used 60 Hz. Because duty cycle was fixed at 50% in every case, the light-on time per train was 100 ms and the total radiant energy delivered per train was therefore identical at 40, 60 and 80 Hz. Pulse frequency is reported per recording and carried as a covariate in the between-recording analyses.

The irradiance ranges used in the two monkeys do not overlap, so irradiance is analyzed within animal and never pooled across animals.

### Electrical microstimulation

Electrical stimulation was generated by a CereStim R96 stimulator (Blackrock Microsystems). Each pulse was biphasic and charge balanced with the anodic phase leading, a phase width of 200 µs and an interphase interval of 60 µs. Amplitudes ranged from 25 to 200 µA, and pulses were delivered at 200 Hz in trains lasting 50 to 200 ms. Pulses were passed through monopolar tungsten electrodes of 280 µm diameter including insulation (FHC Inc.), with impedances between 400 kΩ and 1 MΩ. Recordings were made 0.2 to 1.5 mm below the dura mater. A silver wire placed on the dura served as the reference.

### Visual stimulation and display

Visual stimuli were generated in MWorks v0.10 (https://mworks.github.io) with custom scripts running on an iMac under macOS Mojave. Stimuli were rear-projected by a PROPixx projector (VPixx Technologies) onto a translucent screen (1308 × 737 mm, VPixx Technologies) at 1920 × 1080 pixels and a refresh rate of 120 Hz, on a uniform gray background of 45 cd/m². Animals were head-fixed with their eyes 57 cm from the screen. Gaze position of the left eye was recorded at 1000 Hz with an infrared eye tracker (EyeLink 1000, SR Research).

### Receptive-field mapping

Animals fixated a central point (0.2 dva dot within a 1–1.5 dva window) while wedges or annuli were presented. Wedges with a 5° opening angle were presented sequentially in orientations from 180° to 270° in 2.5° steps (50% overlap). Annulus eccentricities ranged from 1° to 9°, with thickness matched to the cross-sectional width of a wedge at the corresponding eccentricity and spacing chosen for 50% overlap between successive annuli. Both annuli and wedges consisted of a drifting grating with a spatial frequency of 4 cycles/deg and a speed of 3 deg/s. Each trial presented 3 to 10 stimuli (random geometric distribution), each shown for 100 ms. Only trials in which fixation was maintained throughout were analyzed, and animals were rewarded for holding fixation across the full sequence.

### Detection task

Detection was tested in blocks of trials. Each trial opened with a central fixation dot that the animal held within a 1–1.5 dva window for 500 ms (Monkey G) or 700 ms (Monkey C). A jitter of 0–300 ms, drawn from a geometric distribution, was added before onset, so that 500 to 800 ms (Monkey G) or 700 to 1000 ms (Monkey C) elapsed between fixation acquisition and the stimulus or stimulation.

Half the trials of a visual block carried a 1 dva square at the V1 receptive-field location in the lower left quadrant, at a Weber contrast between 0.05 and 30%, accompanied by two response targets in the upper quadrants. The square had no set duration. It was removed as soon as the saccade reached a target, so its duration tracked reaction time. On the other half, the catch trials, the two response targets appeared alone. A saccade to the upper-left target reported the square as present, one to the upper-right target reported it absent. Phosphene-detection blocks were identical except that a 200 ms train of light was delivered to the receptive-field location instead of the square on half the trials. Saccades beginning within 50 ms of onset were discarded as reflexive. The animal had 500 ms to answer, a fixation break before the answer aborted the trial, and every correct answer was rewarded with juice.

A visual block ran about 200 trials and two were run per session. An optogenetic or electrical block ran about 100 trials, half of them with stimulation, and four or five were run per session according to how many irradiances were tested. Each block used a single irradiance, fixed rather than interleaved with others, so irradiance enters the analysis as a covariate across recordings rather than as a dose axis within a session.

### Recording and trial inclusion

Recordings were eligible for analysis if their stimulus-type label matched the condition of interest and their nominal irradiance fell within the analyzed range. A recording was considered electrophysiologically usable if at least one channel showed a stimulation-evoked MUA response peak z ≥ 1. This criterion identified 169 optogenetic recordings: 76 at 635 nm and five at 473 nm in Monkey G, and 51 at 473 nm and 37 at 594 nm in Monkey C. One hundred and one visual recordings met the same criterion: 67 in Monkey G and 34 in Monkey C.

Aborted trials were excluded, including trials with fixation breaks and trials in which the animal maintained fixation without responding to the targets. For electrophysiological analyses, trials containing noise or artifacts were additionally excluded following manual inspection in FieldTrip toolbox ^61^.

### Detection sensitivity

Detection sensitivity was quantified with Signal Detection Theory. Hit rate *H* was computed over signal trials and false-alarm rate *F* over catch trials. Rates of 0 or 1 were corrected by half a trial – *H* → 1 − 1/(2n) or 1/(2n) with *n* the number of signal trials. Sensitivity (d′) and criterion (c) were obtained as d′ = z(*H*) − z(*F*) and c = −½[z(*H*) + z(*F*)], with z the inverse standard normal cumulative distribution. Because catch trials were a fixed 50% of every block and correct rejections were rewarded, criterion estimates are comparable across conditions. Pooling all trials of a condition gives a trial-level d′.

### Choice probability

Because the stimulus is constant, any systematic relationship between firing and choice reflects trial-to-trial covariation between neural activity and behavior rather than stimulus tuning. We computed choice probability (CP) separately in the visual and optogenetic detection conditions from stimulus-present trials, splitting trials by the animal’s reported choice and not by the presence of the stimulus. We excluded trials with reaction time faster than 110 ms. Recordings with flat psychometric functions and d′ ≤ 1 were excluded from the behaviorally selected subset. 38 recordings met both the electrophysiological and behavioral criteria (Monkey G, 26; Monkey C, 12). Irrespective of electrophysiological quality, 70 visual recordings met the behavioral criterion (Monkey G, 43; Monkey C, 27). No corresponding performance-based exclusion was applied to optogenetic recordings, because low detection performance was an outcome of interest rather than an independent indication of recording quality.

For each site the spike rate was measured in a fixed analysis window (20–100 ms after stimulus onset, identical for visual and optogenetic). Trials were then divided into two response distributions according to the choice made on the trial: a preferred**-**choice distribution (trials on which the animal reported the stimulus category that drove the site more strongly) and a non-preferred-choice distribution (the opposite report). In signal-detection terms these play the role of the “signal” and “noise” distributions. Both are drawn from the same fixed stimulus and differ only in the behavioral choice (they are not stimulus-present versus catch trials).

Detection trials spanned several near-threshold contrasts. Pooling them directly would bias CP, because contrast drives both firing and choice: high-contrast trials combine higher firing with mostly-correct (hit) choices and low-contrast trials combine lower firing with mostly-miss choices, so raw pooling manufactures a firing–choice correlation that merely reflects the stimulus ^49^. We therefore computed a “grand” CP in which the responses are standardized within contrast before pooling. Contrasts were grouped into three bins (quantile bins with roughly equal trial counts, chosen so that every bin retained a usable mix of hit and miss trials). Within each bin the single-trial responses were z-scored: each trial’s baseline-subtracted response had the bin’s mean response subtracted and was divided by the bin’s standard deviation:

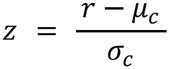

where *r* is the baseline-subtracted response on a given trial, and *µ_c* and *σ_c* are the mean and standard deviation of the responses across all trials in that trial’s contrast bin *c*. Standardizing within a bin re-expresses each response as a deviation from the typical response at the same contrast (in units of that contrast’s variability), which removes the stimulus-driven differences in firing between contrasts. The standardized responses were then pooled across the three bins and a single CP computed from them. Because the between-contrast differences have been removed, this “grand” CP reflects the within-contrast covariation between firing and choice rather than any difference between contrasts.

CP is the area under the receiver-operating-characteristic (ROC) curve separating the preferred- from the non-preferred-choice distribution. Sliding a criterion *θ* across the full range of z-scored responses and plotting, at each *θ*, the fraction of preferred-choice trials exceeding *θ* (the hit rate) against the fraction of non-preferred-choice trials exceeding *θ* (the false-alarm rate) traces the ROC curve; its integral is CP. Equivalently, CP is the normalized Mann–Whitney *U* statistic,

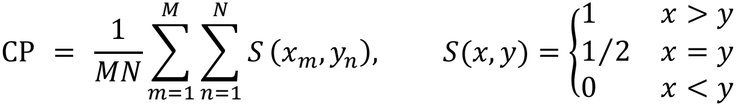

where {*x_m_*} (*M* trials) and {*y_n_*} (*N* trials) are the preferred– and non-preferred-choice responses, respectively. CP therefore lies between 0 and 1.

Each site’s preferred choice was defined by the sign of its stimulus-evoked response, so that CP > 0.5 consistently denotes higher firing preceding the choice toward the site’s preferred stimulus (see ^62^). Without this alignment, stimulus-suppressed sites would yield CP < 0.5 for the same underlying relationship and would cancel the stimulus-driven sites on averaging.

Under this convention:

- CP = 0.5 – firing is unrelated to choice (complete overlap);
- CP > 0.5 – higher firing predicts the choice toward the preferred stimulus;
- CP < 0.5 – higher firing predicts the choice away from it (a “miss”-preferring site);
- CP = 1 – firing perfectly predicts the choice (complete separation).

The null distribution of each site’s CP was obtained by randomly permuting the choice labels (1,000 permutations) and recomputing CP; the two-sided p-value is the fraction of permutations with |CP − 0.5| at least as large as observed. To assess the population without assuming that simultaneously recorded sites are independent, we also used a single choice-shuffle shared across all sites per permutation, which preserves across-site co-fluctuation.

Alongside the stimulus CP we computed a catch *CP* from target-absent (catch) trials, split by the animal’s choice into false-alarm (“*present*”) and correct-rejection (“*absent*”) distributions and scored with the identical ROC procedure. We compared their across-site distributions directly (two-sided Wilcoxon signed-rank test, paired by site). The catch CP serves as an empirical, no-stimulus baseline: with no stimulus available to read out, it is expected at 0.5, so a stimulus CP that exceeds the catch CP indexes choice-related activity that depends on the stimulus rather than on a stimulus-independent response bias.

To follow the development of CP within the trial, the fixed window was replaced by a sliding window (20 ms wide, stepped by 5 ms from 0 to 200 ms after stimulus onset; 37 windows) and CP was recomputed in each window by the identical procedure, yielding one CP time series per site. CP was calculated from hit and miss trials during stimulation and compared with CP from catch trials. The time-course analysis used preference-aligned CP, whereas channel fractions and full-trial distributions were based on raw CP. Cluster p-values were corrected over time and across the three compartments within each animal–condition combination, followed by Bonferroni correction across the four combinations.

### Population state-space analysis

For this analysis we used all sessions in which both optogenetic recordings and visual stimulation were recorded at the same depth and day. All visual recordings of a session were pooled, across contrasts, into one trial set. Each optogenetic stimulation recording was kept separate and is referred to as an optogenetic condition; the conditions of a session usually differed in stimulation intensity. Trial averages were required to contain at least 8 trials for both hits and errors. Of 37 sessions and 94 optogenetic conditions, 23 sessions and 47 conditions met these criteria.

For each session we averaged the visual hit trials to obtain a channels x time matrix and applied principal component analysis (PCA) to it, with channels as variables and time points as observations. The first three components (PC1 to PC3) define what we call the visual subspace: the three directions of the V1 state space along which the response to a detected visual stimulus varied most. The trial-averaged response on visual error trials, and the trial-averaged response on the hit trials of each optogenetic condition, were projected onto these same three eigenvectors. The PCA was never refitted on optogenetic data, so every trajectory is described in the coordinates of the visual response. Projections were computed on the uncentred z-scored data.

Each optogenetic trajectory was compared with the visual hit trajectory of the same session using two measures. Both pair the two trajectories time point by time point over the whole analysis window, so a latency difference counts as dissimilarity.

- Per-component correlation. The Pearson correlation over time between the two traces, separately for PC1, PC2 and PC3.
- Procrustes disparity. The three-dimensional optogenetic trajectory was fitted to the visual one by the optimal translation, rotation or reflection, and uniform scaling (MATLAB procrustes, default settings). The disparity is the residual sum of squared distances after this fit, divided by the sum of squares of the centered visual trajectory. It ranges from 0 (identical shape) to 1 (no shared shape). It measures the joint shape in PC1 to PC3 and is insensitive to size, offset and orientation within the subspace.

At the level of sessions, the per-component correlations and the d′ values were averaged over the optogenetic conditions of each session, so that every session contributed one point. For each component we computed the Pearson correlation between similarity and d′ across sessions. To assess how much each coefficient depended on particular sessions, it was recomputed on 1,000 random subsets of 70% of the sessions, drawn without replacement.

At the level of conditions, the range of Procrustes disparities was divided into 10 bins of equal width. For bins holding at least two conditions, the mean disparity was correlated with the mean d′. The same subsampling check was applied to the populated bins. Significance was assessed with a permutation test: d′ values were shuffled across bins 1,000 times, and p was computed as (k + 1)/(N + 1), with k the number of permutations at least as extreme as the observed coefficient (one-tailed).

To infer the size of the subspace necessary to represent the visual response or the optogenetic stimulation response, we applied a separate PCA to the visual and to the optogenetic response of each session, and counted the components needed to explain 90% of the variance.

### Statistical Analyses

Animals were analyzed separately, with recordings as the unit of analysis unless stated otherwise. Tests were two-sided (α = 0.05) and uncorrected unless stated otherwise. Analyses were performed in MATLAB (MathWorks).

d′ was compared with zero using Wilcoxon signed-rank tests; its confidence intervals are t-based. Hit and false-alarm rates were related with Pearson correlations. Behavioral p-values in the text were Holm-corrected within each analysis across animals and modalities (separately for d′ and criterion over recording days).

Laminar magnitude and latency were compared between conditions with label-permutation tests and between compartments with sign-flip tests (10,000 permutations); the Holm correction covered all 24 contrasts per animal.

Stimulus-level correlations in Fig. 2C were tested by permuting levels (exact for ≤ 8 levels, otherwise 2,000 permutations). Those involving stimulation strength were Holm-corrected within animal across six correlations; MUA– d′ p-values (2,000 permutations) are uncorrected.

Cluster-based tests of hit–miss differences and CP time courses used sign flips across recordings (cluster-forming p < 0.05, 5,000 permutations, maximum cluster mass). CP clusters were corrected across time but not compartments. Window-averaged and within-contrast hit–miss differences were tested with sign-flip tests, Bonferroni-corrected across compartments. Optogenetic equivalence was assessed with two one-sided bootstrap tests (10,000 resamples), using as bounds the same animal’s within-contrast granular visual difference. Dependence on irradiance was tested with Spearman correlations (1,000 permutations). Recording-averaged CP was compared with 0.5 using one-sample t-tests.

## Acknowledgements

We thank the veterinary and animal care staff at the University of Fribourg and the Experimental Animal Center of the University of Bern for their support with animal husbandry, anesthesia and perioperative care. We are grateful to the members of the Primate Neuroscience Platform and the Visual Cognition Lab of Prof Gregor Rainer for helpful discussions on experimental design and analysis, and to the technical and workshop staff of the Department of Neuro– and Movement Sciences for support.

## Data availability

The data supporting the findings of this study are available from the corresponding author on request.

## Code availability

Custom MATLAB code used for signal processing, detection sensitivity, choice probability and population state-space analyses is available from the corresponding author on request.

## Author contributions

M.C.S. conceived the study and supervised the project. M.C.S., J.C.-V., M.F.-K. and K.L. designed the experiments. F.L. and M.C.S. performed the surgical implantations and chamber preparation. M.F.-K. and M.H. performed the viral vector injections. D.G. designed and implemented the electrical stimulation hardware. M.F.-K. and K.L. performed the behavioral training, electrophysiological recordings and optogenetic and electrical stimulation experiments. M.F.-K., K.L. and J.C.-V. wrote the analysis code. M.F.-K. and K.L. analyzed the behavioral, laminar and choice-probability data. J.C.-V. performed the population state-space analysis. M.F.-K., K.L. and M.C.S. wrote the manuscript with input from all authors. All authors read and approved the final version.

